# Leveraging the Angiosperms353 Probe Set for Biomonitoring: a Case Study in *Apera spica-venti*

**DOI:** 10.64898/2026.12.17.774907

**Authors:** E. Kaktiņa, J. Ņečajeva, N. Krasņevska, A. Borodušķe, N. I. Reynolds, B. T. Sinn

## Abstract

Reliable species identification is essential for mapping its distribution and detecting seeds in the soil seed bank. Yet, standard DNA barcodes may lack sufficient resolution among closely related taxa, and limited genomic resources in non-model species often constrain the discovery of new markers. Publicly available, single-copy nuclear target-capture datasets generated for plant phylogenetics, such as Angiosperms353 data sets accessible through the Kew Tree of Life Explorer, offer a practical alternative to sequenced nuclear or plastid genomes for marker development. Here, we used the Angiosperms353 probe set to develop and validate species-specific primers for *Apera spica-venti* (loose silky-bent), a widespread arable weed particularly in winter cereal-growing regions that poses an increasing challenge for sustainable crop production. We designed two primer pairs (BR1 and BR2) targeting Angiosperms353 locus 5326 using Primer3 on *de novo* contigs assembled via HybPiper from publicly available *A. spica-venti* Angiosperms353 read pools. We then documented their species-specificity by testing for amplification against crop and co-occurring weed species in Latvia. To evaluate sequence variation at the primer-binding sites and across the intervening region, we analyzed plant material sampled throughout the geographic range of *A. spica-venti* in Latvia using Sanger and high-throughput amplicon sequencing. Both primer pairs showed high species specificity, and BR2 additionally exhibited complete priming-site conservation in all evaluated genotypes. Haplotype phasing of the BR2 amplicon revealed allelic variation in the locus yet low population structuring among 10 pooled *A. spica-venti* populations, supporting its use both for rapid species identification and for gaining population genetic insights. Overall, this study illustrates how publicly available target-capture data spanning diverse taxa can be repurposed to develop molecular tools for species detection and biomonitoring.

## 1. INTRODUCTION

Over the past few decades, molecular markers and genetic toolkits have transformed weed science and seed ecology by providing high-resolution, objective tools for plant identification and genetic analysis (Nissen et al., 1995; Kress, 2017). Accurate molecular identification is now fundamental to rapid species detection, seed bank auditing, biosecurity screening, and the tracking of genetically modified traits and herbicide resistance mutations in agricultural systems (Fraiture et al., 2015; Heap, 2014; Mitiku et al., 2022; Neve et al., 2009; Zhang et al., 2013). Historically, plant genetic profiling relied on early-generation hybridization and PCR-based markers, such as Restriction Fragment Length Polymorphisms (RFLPs), Random Amplification of Polymorphic DNA (RAPD), and Amplified Fragment Length Polymorphisms (AFLP) (Nissen et al., 1995; Powell et al., 1996). Alongside these, Simple Sequence Repeat (SSR) or microsatellite markers became widely used in population and genetic diversity studies due to their co-dominant inheritance and high reproducibility, relative to those earlier methods (Powell et al., 1996; Vieira et al., 2016). These approaches were followed by standardized DNA-barcoding frameworks based on core plastid and nuclear loci, particularly *rbcL, matK*, and the internal transcribed spacer (ITS) region (CBOL Plant Working Group, 2009; Hollingsworth et al., 2011; Li et al., 2011). While classical barcode loci like ITS continue to be effective for species-specific marker development in some plant systems (China Plant BOL Group et al., 2011; Fantozzi et al., 2025), closely related species and within-species variation can complicate the design of on-target primers and prohibit their use across populations and geographic ranges (Hollingsworth et al., 2016).

These challenges are especially pronounced in non-model species, for which limited genomic resources can constrain the discovery of informative molecular markers (Ekblom and Galindo, 2011). Plant genome features, including gene duplication and polyploidy across the angiosperms (Soltis et al., 2009; Soltis and Soltis, 2016), often further complicate the identification of genuinely single-copy nuclear loci (Duarte et al., 2010; Panchy et al., 2016). A separate challenge arises when working with degraded samples: DNA degradation in herbarium specimens and soil can compromise DNA integrity and may reduce the recovery of longer fragments (Staats et al., 2011; Sirois and Buckley, 2019). Comparative analyses of complete plastid genomes can identify candidate regions for species discrimination (Su et al., 2023; Zhang et al., 2024) but depend on suitable genomic sequences being available, and the plastid genome is characterized by a lower substitution rate than that of the nucleus (Drouin et al., 2008), which can inhibit species-specific marker development. Thus, methods that rely on existing sequence data rather than a complete reference or plastid genome can make marker development more accessible. Target-capture datasets, coupled with automated bioinformatic workflows, may offer such an alternative.

In a target-capture approach, probe sequences (or “baits”) hybridize to complementary fragments in prepared genomic-DNA libraries, enriching selected regions for sequencing (Jones and Good, 2016). Because many loci can be captured in parallel, the resulting data may provide a broader pool of candidate regions for marker development than conventional approaches based on one or a few barcode loci. After sequencing, target loci can generally be recovered using one of two strategies: assembling reads *de novo* and matching the resulting contigs to target sequences or mapping reads to target sequences and then assembling the mapped reads for each locus (McLay et al., 2021). Tools such as PHYLUCE, HybPiper, and SECAPR support these strategies in different ways (Johnson et al., 2016; McLay et al., 2021). Regardless of the chosen pipeline strategy, a well-defined reference file containing the target loci sequences is a fundamental requirement (McLay et al., 2021). Among these tools, HybPiper has become widely adopted for processing target-capture data because its read-mapping approach efficiently recovers both exons and, when available, flanking intron sequences (Johnson et al., 2016).

One widely used target-capture set is Angiosperms353, a probe set designed to recover 353 putatively single-copy nuclear genes across the flowering plants (Johnson et al., 2019). The toolkit employs hybridization-based sequence capture (Hyb-Seq) using a pool of RNA baits to selectively enrich conserved loci directly from extracted genomic DNA. Its ability to recover target loci from degraded material has made it useful for studies involving aged herbarium specimens (Brewer et al., 2019). Angiosperms353 has become a common source of single-copy nuclear loci for phylogenetic studies (Baker et al., 2021; McDonnell et al., 2021). These loci help overcome the limitations of standard barcodes and chloroplast regions, which often lack enough genetic variation, though duplications of nuclear genes due to polyploidy are commonplace (Baker et al., 2021). Although initially developed for phylogenetic studies, these loci have recently been applied to population-genetic questions, indicating their potential for analyses at the species and population levels (Liang et al., 2025; Slimp et al., 2021). The recovery and mapping efficiency of these nuclear loci has been significantly enhanced through integration with the One Thousand Plant Transcriptomes initiative data (Carpenter et al., 2019; One Thousand Plant Transcriptomes Initiative, 2019) by leveraging those transcriptomes to yield a diverse mapping library to increase locus recovery in non-model systems (McLay et al., 2021). The growing use of Angiosperms353 in plant phylogenetics has generated sequence data for a broad range of taxa, especially non-model systems. Thousands of these datasets are publicly accessible through the Kew Tree of Life Explorer, creating opportunities to reuse existing target-capture sequences beyond their original purpose (Baker et al., 2022). Pairing target-capture data with automated primer-design tools such as Primer3 could therefore help convert genomic resources into accessible diagnostic markers (Rozen and Skaletsky, 2000; Untergasser et al., 2012).

*Apera spica-venti* (L.) P. Beauv. (*Poaceae*; loose silky-bent) is a grass species that is a common agricultural weed in Europe (Soukup et al., 2006). This species is one of the dominant weeds in winter wheat crops in Latvia (Hofmeijer et al., 2021), where lack of effective control leads to substantial yield decrease of cereal crops (Melander et al., 2008). Investigating *A. spica-venti* in soil seed banks presents notable methodological hurdles. Although the seeds are relatively short-lived (Warwick et al. 1985), they can accumulate in large quantities within the soil (Sławiński and Gołąbek, 2010). Their small size makes visual inspection and physical localization in soil cores difficult, while traditional emergence-based assays are time-consuming and can take several weeks or months. Thus, molecular methods for detecting seeds in soil could enable rapid and efficient monitoring. However, *A. spica-venti* is an obligate outcrossing species with high genetic diversity within local populations (Warwick et al., 1987), which can complicate the design of primers that are both species-specific and effective across populations. When full reference genomes are unavailable, as was the case for *A. spica-venti* until just recently (Lemas et al., 2025) and remains true for most non-model weeds, developing primer design approaches that do not require whole-genome sequences is critical for expanding biomonitoring. Publicly available nuclear data from target-capture probe sets, such as the Angiosperms353 data sets available via the Kew Tree of Life Project (Baker et al., 2022), offer an ideal resource to bridge this gap.

The aim of this study was to leverage publicly available Angiosperms353 sequencing data obtained via the Kew Tree of Life Explorer to develop a nuclear detection system for *A. spica*-*venti*. Our objectives were to: (1) design species-specific primers for use with fresh material and soil seed-bank samples; (2) test primer specificity against potentially co-occurring agricultural weed species; and (3) assess variation in the primer-binding sites and intervening sequence across the geographic range of *A. spica*-*venti* in Latvia. Our study illustrates how publicly available target-capture data spanning diverse taxonomic groups and applications can be repurposed to develop molecular tools for species detection and biomonitoring.

## 2. MATERIALS AND METHODS

### 2.1. Field sampling and weed panel selection

In July 2024, *A. spica-venti* samples were collected from 10 infested arable fields across Latvia (Figure 1). At each location, stem and leaf tissue was collected from 30 randomly selected individual plants, maintaining a minimum distance of five meters between sampled individuals. Additionally, mature seeds were collected from 30 individuals at seven of these locations (indicated by seed icons in Figure 1). To help ensure genotypic representation of the sampled individuals, seeds were harvested either directly from the plants used for vegetative tissue collection or from the immediate neighbouring plant. All fresh vegetative tissue samples were immediately placed in boxes with cooling elements, then transported to the laboratory, and stored at - 80°C prior to DNA extraction. Collected seeds were dried at 40 °C for 24 hours and subsequently stored in airtight containers at room temperature. A total of 300 vegetative tissue samples (stems and leaves) and 210 seed samples were collected.

**Figure 1.**
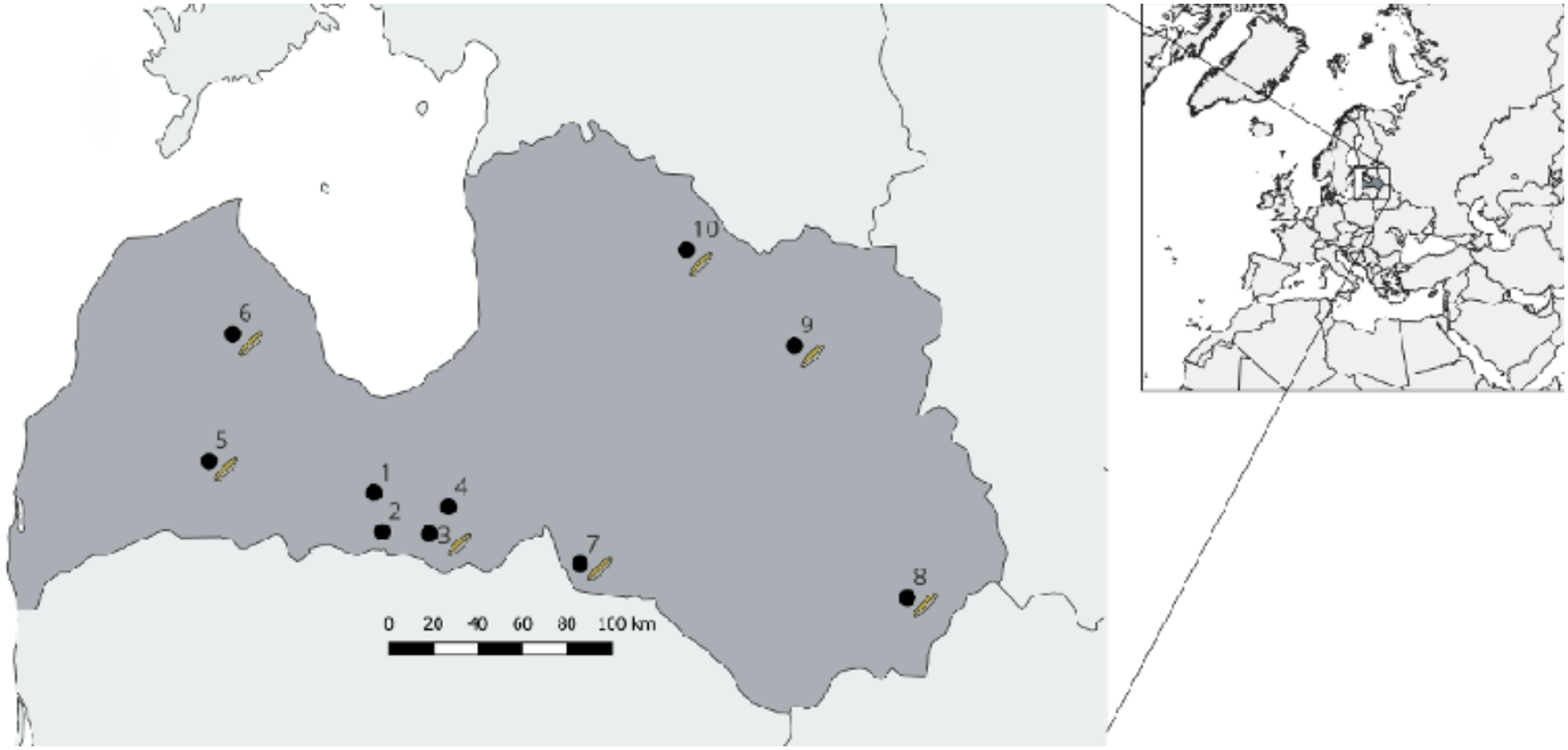
Collection sites of the sampled *Apera spica-venti* populations across Latvia. Numeric labels (1–10) indicate individual population identifiers; seed icons mark populations where mature seeds were harvested in addition to vegetative tissue. The base map was generated in QGIS v4.2.3 using the Natural Earth dataset 10m cultural vectors map (v5.1.1).

### 2.2. Weed and crop panel establishment

To evaluate the specificity of the designed primers, a plant panel comprising species potentially co-occurring with *A. spica-venti* was established (Table S1). This panel comprised 20 of the most abundant arable weed species in Latvia, collected in collaboration with the Institute of Plant Protection Research “Agrihorts” (Latvia University of Life Sciences and Technologies). Additionally, winter wheat (*Triticum spp*.) and barley (*Hordeum vulgare*) were included in the panel to test for potential cross-reactivity with major local crop species. Leaf tissue was harvested from mature plants or young seedlings and was stored at -80°C prior to DNA extraction. From the initial pool of 22 species, 20 weed and two crop species meeting DNA quality and yield criteria were selected for downstream specificity testing. Additionally, genomic DNA was extracted from seedlings of black-grass (*Alopecurus myosuroides*) to enable targeted specificity testing against a closely related grass weed species. The seeds of *A. myosuroides* were provided by the Lithuanian Research Centre for Agriculture and Forestry.

### 2.3. DNA extraction and Quantification

DNA extraction protocols were tailored based on the sample type and downstream application. For *A. spica-venti* population analysis via Sanger sequencing and NGS, genomic DNA was isolated from vegetative tissue (maximum 0.2 g) using a modified CTAB method (Doyle and Doyle, 1987). To eliminate potential PCR inhibitors, 1% (v/v) β-mercaptoethanol and 0.1% (w/v) polyvinylpyrrolidone (PVP) were added to the standard CTAB lysis buffer. Tissue samples were mechanically disrupted either manually using a glass rod or homogenized using a Retsch MM301 mixer mill (Retsch GmbH, Haan, Germany) with a 3-mm metal bead for two cycles of 30 s at 30 Hz in the lysis buffer.

For the weed and crop panel samples, DNA was isolated using the DNeasy PowerSoil Pro Kit (Qiagen, Hilden, Germany) to enable high-throughput processing and ensure uniform inhibitor removal across diverse plant taxa. To serve as positive controls during primer specificity testing, *A. spica-venti* DNA was extracted from both laboratory-grown leaf tissue and seeds (from Population 3) alongside the plant panel with the same kit. Tissue samples were placed in 2-mL microcentrifuge tubes containing CD1 buffer and a ceramic sphere from Lysing Matrix A (MP Biomedicals, Solon, OH, USA), and disrupted in the Retsch MM301 mixer mill for two cycles of 30 s at 30 Hz. Subsequent extraction steps strictly followed the manufacturer’s instructions. DNA concentration and purity was evaluated using a NanoDrop spectrophotometer (NanoDrop 2000; Thermo Fisher Scientific, Waltham, MA, USA), while double-stranded DNA concentration of *A. spica-venti* population samples was accurately quantified using the QuantiFluor dsDNA System (Promega, Madison, WI, USA). Samples with very low yield were re-grown from seed under greenhouse conditions, and DNA was successfully re-extracted from fresh seedling leaf tissue. Prior to downstream analysis, when possible, *A. spica-venti* population DNA samples were diluted with PCR-grade water to a standardized working concentration of 5 ng/µL, but weed and crop panel samples and *A. myosuroides* samples to 10 ng/µL.

### 2.4. Primer Design

Primers were designed *in silico* from a subset of Angiosperms353 loci using publicly available sequences and bioinformatic tools. Illumina HiSeq reads (PRJEB49299; ERR7622368; 821,935 paired-end reads) sequenced as part of the Kew Tree of Life Project (data release 2.0; Baker et al., 2022) were used to assemble *A. spica*-*venti* Angiosperms353 loci. Loci were assembled with HybPiper (v2.1.3; Johnson et al., 2016) under default parameters in nucleotide mode (--bwa), using BWA (v0.7.18; Li and Durbin, 2009) for read mapping. To maximize locus recovery in this non-model species, the expanded mega353 target file, which provides broader taxonomic representation across each Angiosperms353 locus, was supplied as a drop-in replacement for the standard Angiosperms353 target file (McLay et al., 2021). Candidate loci were shortlisted based on Ottenlips et al. (2021), who demonstrated the efficacy of intron-containing Angiosperms353 loci for species-level inferences and characterized their parsimony informative and variable sites.

Ten loci were shortlisted for primer design by finding the union of the longest assembled contigs shared with Ottenlips et al. (2021) that HybPiper did not flag as paralogs and mapped to a single target locus. Primers were designed in Geneious Prime software (v2025.2.2; Biomatters Ltd., Auckland, New Zealand; https://www.geneious.com) via a modified version of Primer3 (v2.3.7; Untergasser et al., 2012) with default settings, with minimum, optimal, and maximum primer lengths set to 20, 25, and 27 bp, respectively. To enrich for species-specific primers, Primer3 was supplied with a collection of off-target loci comprising the complete mega353 target sequences combined with *Alopecurus myosuroides* Angiosperms353 loci, which were obtained as assembled contigs via the Kew Tree of Life Explorer (https://treeoflife.kew.org/tree-of-life). *A. myosuroides* was included in the off-target filter as it was the closest relative of *A. spica*-*venti* for which Angiosperms353 loci were available at the time of primer design. Two primer pairs, BR1 and BR2, targeting locus 5326 were selected for wet-lab testing, because their properties and projected products fell within optimal ranges, and both successfully passed Primer3 off-target filtration and consensus sequence amplification tests. The scheme illustrating the species-specific primer design workflow is presented in Figure S1.

All sequence alignments and variants presented in this study were visually inspected and exported for figure preparation using Geneious Prime v2026.1.3. Sequences were aligned using the Geneious Alignment tool with default settings (65% similarity) or mapped to the reference sequence using Geneious Mapper with default settings (highest sensitivity; no fine-tuning).

### 2.5. Primer Specificity Testing and PCR Optimization

The species specificity of the candidate primer pairs (BR1 and BR2) was evaluated via PCR and agarose gel electrophoresis using genomic DNA extracted from the weed and crop panel, as well as the closely related grass weed *A. myosuroides*, alongside *A. spica-venti* target control samples. To confirm template DNA quality and exclude false-negative results due to PCR inhibition, a plant-specific internal transcribed spacer (ITS) primer pair, ITS-p5/ITS-u2 (Cheng et al., 2016), was used as a positive internal control.

Following preliminary optimization of annealing temperatures and primer concentrations, PCR assays were performed in a total volume of 20 µL containing 1X HOT FIREPol reaction buffer, 0.9 U HOT FIREPol DNA Polymerase (Solis BioDyne, Tartu, Estonia), 1.625 mM MgCl_2_, 0.2 mM of each dNTP (Thermo Scientific), 0.25 µM of each forward and reverse primer, and 3.0 µL template DNA (normalized to 10.0 ng/µL). Reactions were run in 96-well plates under the following thermal cycling conditions: initial denaturation at 95 °C for 12 min; 31 cycles of denaturation at 95 °C for 30 s, annealing at 59 °C for 30 s, and extension at 72 °C for 30 s; followed by a final extension at 72 °C for 7 min. A non-template negative control (NTC) substituting template DNA with PCR-grade water was included in every run. To test off-target binding thresholds in *A. myosuroides*, reactions were run across an elevated annealing temperature gradient (64.0-67.5 °C) for 35 cycles, keeping all other PCR parameters identical. PCR products were visualized by 1.5% agarose gel electrophoresis, with amplicon sizes estimated against a 50 bp DNA Ladder (Thermo Scientific).

### 2.6. Assessment of Primer-binding Site Variability Across Genotypes

#### 2.6.1. Sanger Sequencing

To assess potential nucleotide variation at candidate primer-binding sites prior to high-throughput sequencing, initial Sanger sequencing screening was performed for one sample from each of 10 *A. spica-venti* populations across Latvia. One representative sample per population displaying a distinct, high-yield band on agarose gel was used. Primers for Sanger sequencing were designed using Primer3Plus (v3.3.0), which uses Primer3 (libprimer3 release 2.6.1; Untergasser et al., 2012) with default settings. A 400 bp region of Angiosperms353 locus 5326, comprising the 100 bp target amplicon sequence (BR1 or BR2) flanked by 150 bp on both the 5′ and 3′ ends, was used as the template sequence. Primer sequences are listed in Table 1. Amplification of the BR2 region was primarily performed using the primer pair Sang_BR2_F1 and Sang_BR2_R, except for two samples where Sang_BR2_F2 was substituted for Sang_BR2_F1 due to primer Sang_BR2_F1 binding site sequence variation.

**Table 1.**
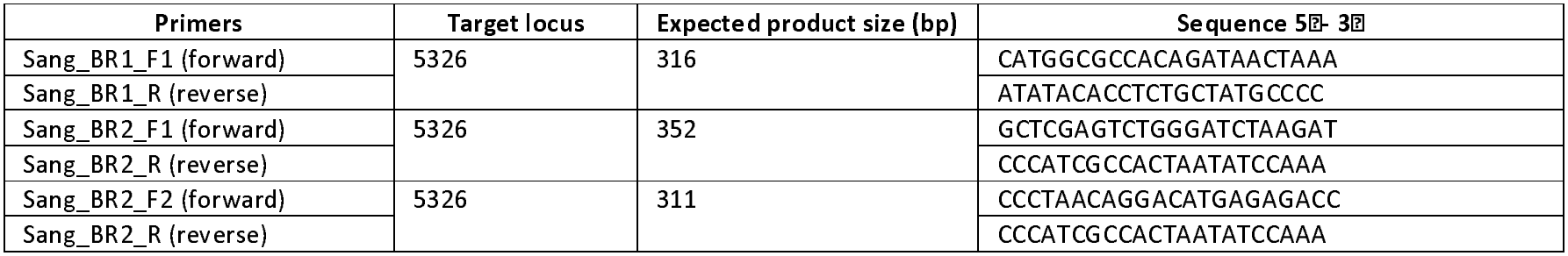
Primers used for target locus Sanger sequencing.

PCR amplification was conducted using Phusion ^™^High-Fidelity DNA Polymerase (Thermo Scientific). The thermal cycling conditions comprised an initial denaturation at 98 °C for 30 s, followed by 35 cycles of 98 °C for 10 s, 61 °C for 30 s, and 72 °C for 30 s, with a final elongation step at 72 °C for 5 min. PCR reactions were performed in a total volume of 20 µL containing 1X Phusion HF Buffer, 0.2 mM of each dNTP (Thermo Scientific), 0.25 µM of each forward and reverse primer, 0.4 U (0.2 µL) Phusion High-Fidelity DNA Polymerase (Thermo Scientific), and 2.0 µL template DNA (normalized to 10 ng/µL).

Amplification was verified via 1.5% agarose gel, and Sanger sequencing was conducted by GenEra (Riga, Latvia). Raw Sanger trace reads were processed and aligned in Geneious Prime v2025.2.2. For each sample, forward and reverse reads were trimmed using an error probability limit of 0.05 to remove low-quality terminal ends. High-quality forward and reverse reads were then aligned using the Geneious Alignment tool with default settings (65% similarity) to extract consensus sequences for each population. All extracted consensus sequences were subsequently mapped to the *A. spica-venti* locus 5326 assembled by HybPiper using Geneious Mapper with default settings.

#### 2.6.2. High-Throughput Amplicon Sequencing

To evaluate sequence variability across population cohorts at high throughput, targeted amplicon sequencing was conducted using the Illumina MiSeq platform. Amplicon libraries were generated using the same locus-specific primer sequences (Table 1) modified with 5′ Illumina overhang adapters (Table 2).

**Table 2.**
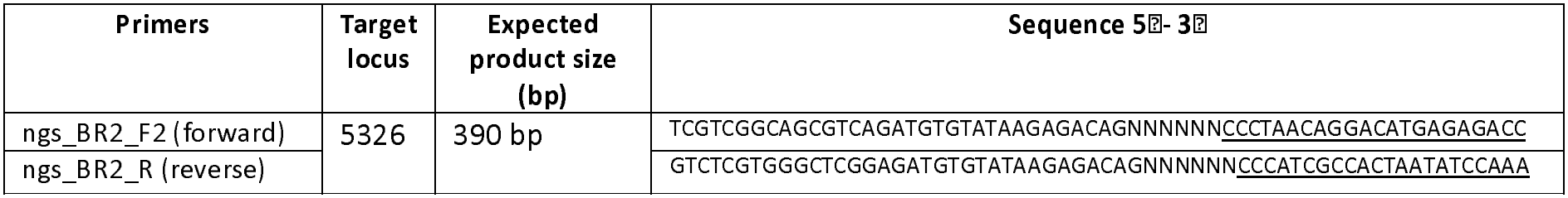
NGS primers used for target locus sequencing. Illumina adapter sequences are shown in plain text, and locus-specific primer sequences are underlined.

Following thermal cycle optimization, PCR assays were performed in a total volume of 15 µL containing 1X Phusion HF Buffer (Thermo Scientific), 0.2 mM of each dNTP (Thermo Scientific), 0.2 µM of each forward and reverse primer, 0.3 U (0.15 µL) Phusion High-Fidelity DNA Polymerase (Thermo Scientific), and 3.0 µL template DNA (normalized to 5.0 ng/µL). The following thermal cycling conditions were applied: initial denaturation at 98 °C for 30 s; 33 cycles of 98 °C for 10 s, 60 °C for 30 s, and 72 °C for 8 s; with no final extension step.

Following amplification, individual PCR products were assessed on a 2.7% (w/v) agarose gel, quantified using the QuantiFluor dsDNA System and normalized to 2 ng/µL with PCR-grade water. To create population-level representative pools, equal volumes (2 µL) of normalized individual PCR products from the same population were combined into a single pooled sample (final volume range: 56-60 µL, corresponding to 28-30 successfully amplified individual samples per population). Final amplicon library preparation, quality control, and sequencing were performed by the National Institute of Research and Innovation (NIRI) (Riga, Latvia).

Briefly, the concentration of the pooled PCR product for each of 10 populations was measured using Qubit dsDNA HS Assay Kit on Qubit 2.0 Fluorometer (Thermo Fisher Scientific). In the second PCR, 4 ng of amplicon was used for index attachment, employing i7 and i5 index primers from a custom-ordered Nextera XT Index Kit (Illumina Inc., San Diego, CA, USA) supplied by Metabion International AG (Planegg, Germany). Phusion U Multiplex PCR Master Mix (Thermo Scientific) was used, PCR reaction was conducted with the following cycling protocol: denaturation at 98 °C for 30 s, 35 cycles of 98 °C for 10 s, 67 °C for 15 s, 72 °C for 15 s, and fragment elongation at 72 °C for 7 min. The indexed amplicons were purified using NucleoMag magnetic beads (Macherey-Nagel, Düren, Germany). Amplicon quality and yield were assessed with the Agilent High Sensitivity DNA kit on an Agilent 2100 Bioanalyzer (Agilent Technologies, Santa Clara, CA, USA), and with the Qubit dsDNA HS Assay Kit on Qubit 4.0 Fluorometer. Prior to sequencing, all samples were diluted to 10 pM and pooled. Paired-end sequencing was performed using 500 cycles with the MiSeq Reagent Kit v2 on an Illumina MiSeq platform. Sequence reads were demultiplexed using Illumina MiSeq Reporter Software (Illumina Inc.), followed by quality filtering and trimming using fastp v1.1.0 (Chen et al., 2018; Chen, 2025). The 5′ and 3′ ends of reads were trimmed (-f 6, -F 6, -5 20, -3 20), along with quality filtering (-q 20) and minimum length filtering (-l 50).

### 2.7. Bioinformatics and Data Processing of Next-Generation Sequencing Data

Variants and their genotypes were inferred using a modified version of the ISSRseq pipeline (Sinn et al., 2022), which we customized for amplicon sequencing and explain in brief below. All bioinformatic scripts used are available via our Git repository (https://github.com/ekaktina/Apera). A 400 bp span of the *A. spica-venti* genome (Lemas et al., 2025), corresponding to Angiosperms353 locus 5326 and containing the 100 bp target amplicon sequence of BR2 flanked by 150 bp of genomic context on both the 5′ and 3′ ends was supplied to ReferenceBased.sh with ISSR motif, primer, and quality trimming disabled. CreateBAMs.sh used BBmap (v39.11; Bushnell, 2020) to map reads to our reference sequence using default settings and with killbadpairs enabled. BBmap was used to output alignments in BAM format which were passed to the sort.sh script supplied with BBTools (v39.11; Bushnell, 2020) to create sorted BAM files, which were then indexed using SAMtools (v1.23; Li et al., 2009). PCR duplicate read detection and flagging was removed from CreateBAMs.sh to adapt the pipeline for amplicon sequencing. AnalyzeBAMs.sh inferred variants using GATK (v4.6.1.0; McKenna et al., 2010; Van der Auwera and O’Connor, 2020), but the script was customized to use Mutect2 (Benjamin et al., 2019) rather than HaplotypeCaller. Mutect2 builds upon the framework of HaplotypeCaller in that it is a probabilistic, read alignment-based tool but differs in that it is specifically designed to detect rare somatic variants using a Bayesian framework. For example, causal somatic variants underlying tumors in mixed tissue samples might not only be multiallelic but comparatively low coverage. Our pooling of individuals within each population means that we need to detect alleles present in up to 30 diploid individuals in deep, amplicon-based sequencing. The presence of a single alternative allele in a single individual, assuming a complete lack of both PCR-bias and batch-effects, could theoretically be supported by just 1.66% of the reads from one of our populations. In order to confidently detect variants within and across our populations, Mutect2 was run in tumor-only mode using default settings, aside enabling genotyping of germline sites (--genotype-germline-sites true), increasing minimum read mapping quality to 30 (--minimum-mapping-quality 30), disabling PCR duplicate filtration (--disable-read-filter NotDuplicateFilter), retaining all underlying reads for each site during realignment (--max-reads-per-alignment-start 0), and setting --af-of-alleles-not-in-resource set to 1.66. The --af-of-alleles-not-in-resource parameter represents a baseline population allele fraction which was set to one divided by the number of pooled samples multiplied by their ploidy. Putative variants were filtered using the GATK function FilterMutectCalls which applies a Bayesian framework to filter alleles for suspected methodological artifacts such as PCR slippage, using default parameters. Germline single nucleotide polymorphisms (SNPs) and indels filtered by Mutect2 were retained by passing a custom JEXL expression to the GATK function SelectVariants (see AnalyzeBAMs.sh for full expression). Variants and their metadata, including inferred allele frequencies, were output in VCF format (Danecek et al., 2011). Scored variants and supporting BAM files were manually inspected in Geneious Prime.

Pool-seq adjusted population genetic parameters were inferred using a custom Python script (poolseq_popgen.py; see Data Availability Statement), generated in collaboration with Gemini 4 Argon (Google; accessed November 2026), especially for porting the calculations of Hivert et al. (2018) into Python. All generated code was manually inspected, tested, and verified by the authors. In brief, the script uses the Mutect2 VCF fragment-based allele depth (FAD) output, sorted BAM files, and the number of individuals pooled per population to output phased haplotypes and allele frequencies. We used the pysam module (Li et al., 2009) to reconstruct full-length phased haplotypes from each BAM file, requiring MAPQ ≥ 30 and Q ≥ 20 and retaining the highest quality call when reads overlapped. SNP and haplotype unbiased *F*_ST_ were inferred using the ANOVA method-of-moments method (Hivert et al., 2018) which accounts for coverage and sampling variance across populations for sequencing pools representing pools of individuals. Negative method-of-moments per haplotype and pairwise estimates were adjusted to zero. The number of individuals sampled per population was used to set the haploid chromosome sampling size of each pool, which varied from 2*N* = 56-60 corresponding to our sampling of 28-30 diploid individuals per population, with sub-singleton allele and haplotype counts below half of a single chromosome copy (< 0.5/2*N*) adjusted to zero. NumPy (v2.4.6; Harris et al., 2020) was used for calculations, pandas (v3.0.6; McKinney, 2010) was used to output tables, and figures were generated with Matplotlib (v3.11.2; Hunter, 2007).

## 3. RESULTS

### 3.1. DNA Extraction and Quality Control

Genomic DNA extractions from field-collected vegetative tissues yielded a mean concentration of 93.40 ± 90.04 ng/μL (ranging from 1.85 to 433.30 ng/μL), reflecting substantial variability in tissue quality and extraction efficiency. While A_260_/A_280_ absorbance ratios consistently met acceptable purity standards (1.8-2.0), A_260_/A_230_ ratios exhibited broad variation (0.26-2.02), indicating variable carryover of plant secondary metabolites or polysaccharides. Because spectrophotometry can overestimate nucleic acid yields in the presence of co-extracted contaminants, samples were subsequently quantified fluorometrically, yielding a mean double-stranded DNA (dsDNA) concentration of 11.70 ± 7.05 ng/μL. Based on these fluorometric measurements, samples were normalized to a final working concentration of 5.0 ng/μL for PCR amplification, with template input volumes adjusted accordingly for any remaining low-yield samples.

Stock concentrations for the weed and crop panel and *A. spica-venti* positive controls ranged from 7.2 to 263.0 ng/μL prior to standardization to a working concentration of 10.0 ng/μL. Overall, 16 out of 21 evaluated weed species yielded ≥20 ng/μL, and only one species yielded <10 ng/μL, demonstrating sufficient yield across samples despite limited initial tissue mass. For the weed and crop species, A_260_/A_280_ ratios were mostly optimal, whereas A_260_/A_230_ ratios ranged from very low values of 0.01 to 1.91 (Table S1), indicating possible sample impurities.

### 3.2. *In Silico* Primer Candidates and Selection

To design locus-specific primers, a candidate shortlist of 10 targeted loci from the Angiosperms353 panel was selected, and a total of 20 primer pairs (two pairs per locus) were generated. Since Angiosperms353 locus 5326 was the first target for which primers were successfully generated, its two candidate primer sets (Table 3) were selected to undergo *in silico* evaluation and downstream laboratory testing across *A. spica-venti* population samples and the weed and crop panel.

**Table 3.**
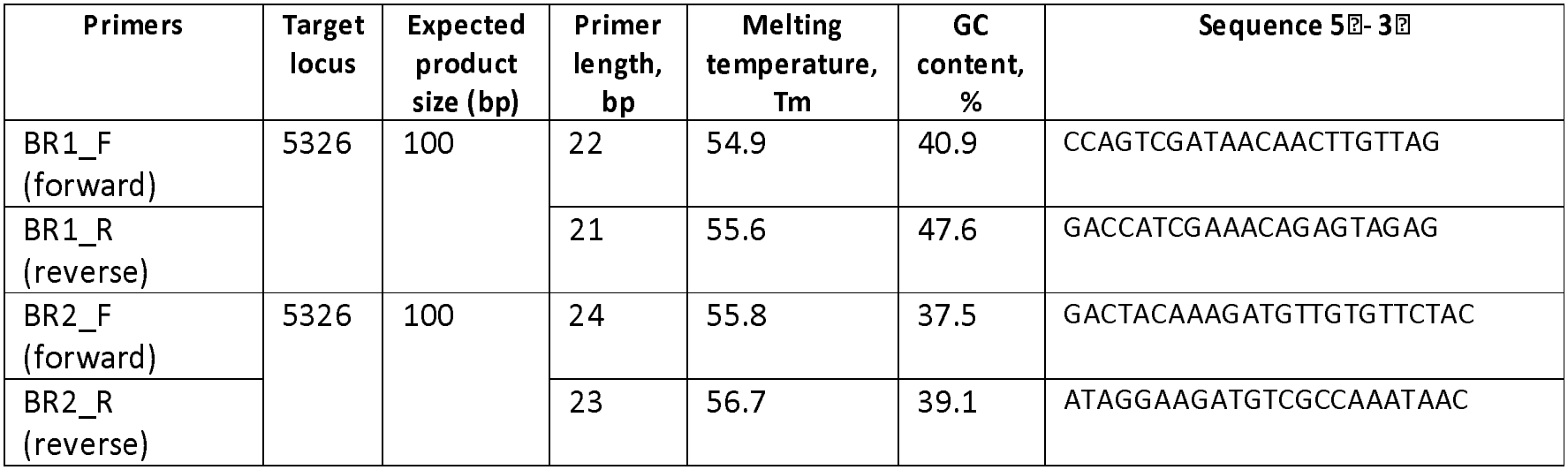
Primers designed using Angiosperms353 custom primer design workflow.

*In silico* sequence alignment performed in Geneious Prime revealed that the full-length *A. spica-venti* locus 5326 reference sequence (extracted via HybPiper) and both designed primer pairs exhibited 100% sequence identity to the published *A. spica-venti* reference genome (Lemas et al., 2025) (Figure 2). The target region corresponds to a protein-coding gene mapped to Chromosome 7. Both primer pairs generated 100 bp amplicons, with their target binding sites positioned 349 bp apart. Alignment with Angiosperms353 locus 5326 from the closely related *A. myosuroide*s revealed the presence of multiple substitutions and indels in both the primer annealing sites and their intervening sequences (Figure 3).

**Figure 2.**
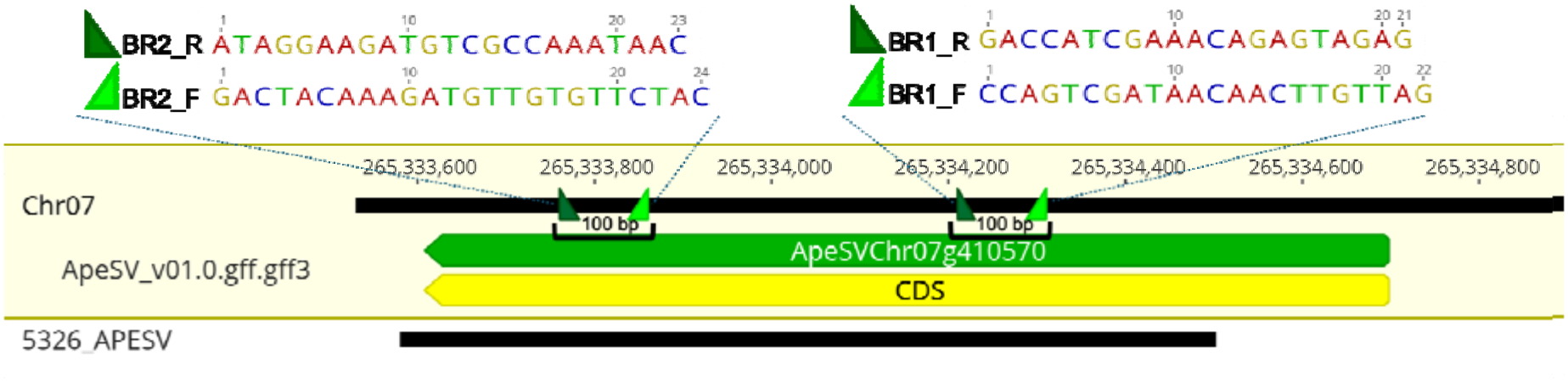
*In silico* alignment of the *Apera spica-venti* locus 5326 sequence (5326_APESV) against the annotated *A. spica-venti* reference genome (v1.0; Lemas et al. 2025) shows 100% sequence identity. The locus sequence was extracted via HybPiper and mapped to its corresponding genomic region to verify structural organization and primer placement. Annotations indicate the relative genomic coordinates and binding site positions of the two candidate primer pairs (BR1 and BR2) within the target region.

**Figure 3.**
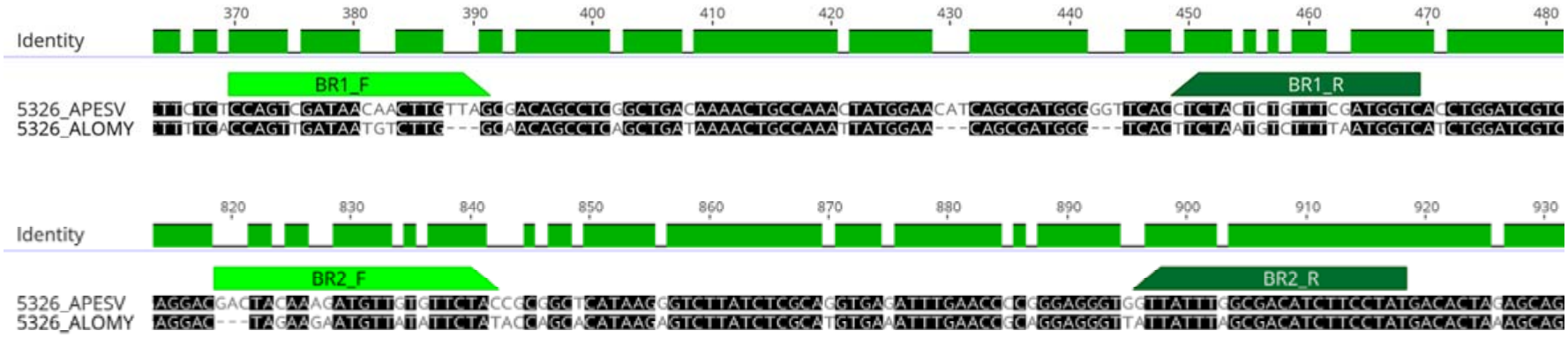
*In silico* sequence alignment of the candidate primer-binding regions (BR1 and BR2) within locus 5326 (retrieved via HybPiper) for *Apera spica-venti* (5326_APESV) and the closely related grass weed *Alopecurus myosuroides* (5326_ALOMY), illustrating nucleotide mismatches in the non-target species. Bases not highlighted with a black background are mismatched bases.

### 3.3. Primer Specificity Against Arable Weed and Crop Panel

Universal plant specific ITS primers (Cheng et al., 2016), used as a positive control for template quality, successfully amplified a single, distinct band across all tested weed, crop, and *A. spica-venti* DNA samples, confirming sufficient DNA integrity and the absence of PCR inhibitors across extractions. In contrast, amplification using the candidate primer pairs BR1 and BR2 was restricted exclusively to *A. spica-venti* samples. No cross-reactivity or off-target amplification was observed for any of the 20 non-target arable weed species or the crop controls (*Hordeum vulgare* L. and *Triticum* sp.). The resulting amplicons for both BR1 and BR2 co-migrated with the expected size of 100 bp on a 1.5% agarose gel (Figure 4), confirming high species specificity for *A. spica-venti*.

**Figure 4.**
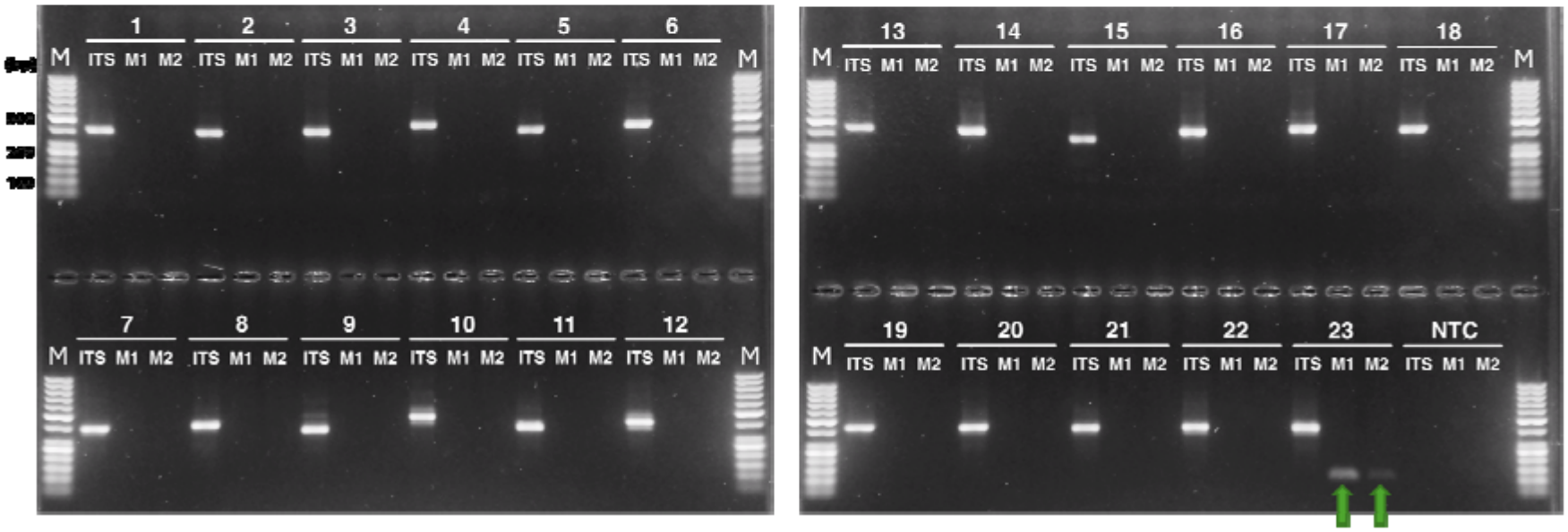
Agarose gel (1.5%) electrophoresis demonstrates species-specific PCR amplification of *Apera spica-venti* using candidate primer pairs BR1 (M1) and BR2 (M2), with no off-target products detected across a panel of 20 common arable weed and two crop species. Plant-specific internal transcribed spacer (ITS) primers serve as an amplification positive control, confirming template DNA integrity across all tested samples. Green arrows indicate the expected ∼100 bp target amplicons produced exclusively in *A. spica-venti* samples by both candidate primer pairs. Lanes: M – 50 bp DNA Ladder (Thermo Scientific); 1 – *Atriplex patula*; 2 – *Avena fatua*; 3 – *Bromus mollis*; 4 – *Capsella bursa-pastoris*; 5 – *Chenopodium album*; 6 – *Cirsium arvense*; 7 – *Echinochloa crus-galli*; 8 – *Elymus repens*; 9 – *Fumaria officinalis*; 10 – *Galeopsis tetrahit*; 11 – *Galium aparine*; 12 – *Lamium purpureum*; 13 – *Matricaria inodora*; 14 – *Papaver rhoeas*; 15 – *Polygonum aviculare*; 16 – *Polygonum lapathifolium*; 17 – *Sinapis arvensis*; 18 – *Sonchus arvensis*; 19 – *Stellaria media*; 20 – *Viola arvensis*; 21 – *Hordeum vulgare L.*; 22 – *Triticum sp*.; 23 – *A. spica-venti*.

In addition, both candidate primer sets were evaluated across an annealing temperature gradient using DNA from black-grass (*A. myosuroides*), a closely related grass weed species, as an alternative template. To guarantee target specificity against close relatives, higher annealing temperatures were evaluated to determine the threshold for eliminating potential off-target binding. For both BR1 and BR2, off-target PCR amplification in *A. myosuroides* was eliminated at annealing temperatures of 65 °C and above (Figure S2).

### 3.4. Sanger Sequencing Evaluation of Target-site Polymorphisms

Sanger sequencing of the locus region targeted by candidate set BR1 revealed substantial sequence heterogeneity among population samples compared to the *A. spica-venti* genome reference sequence of locus 5326. The forward primer site of BR1 contained two single nucleotide polymorphisms (SNPs) at positions 16 and 18 (from the 5’ end) in samples from populations 5, 6, and 9, and a single SNP at position 16 in population 4 (Figure 5A). The reverse primer site for BR1 exhibited even greater polymorphism, containing SNPs at positions 5, 12, 14, 19, and 21 in populations 5, 6, and 9, as well as at positions 5, 14, 19, and 21 in population 4 relative to the reference sequence.

**Figure 5.**
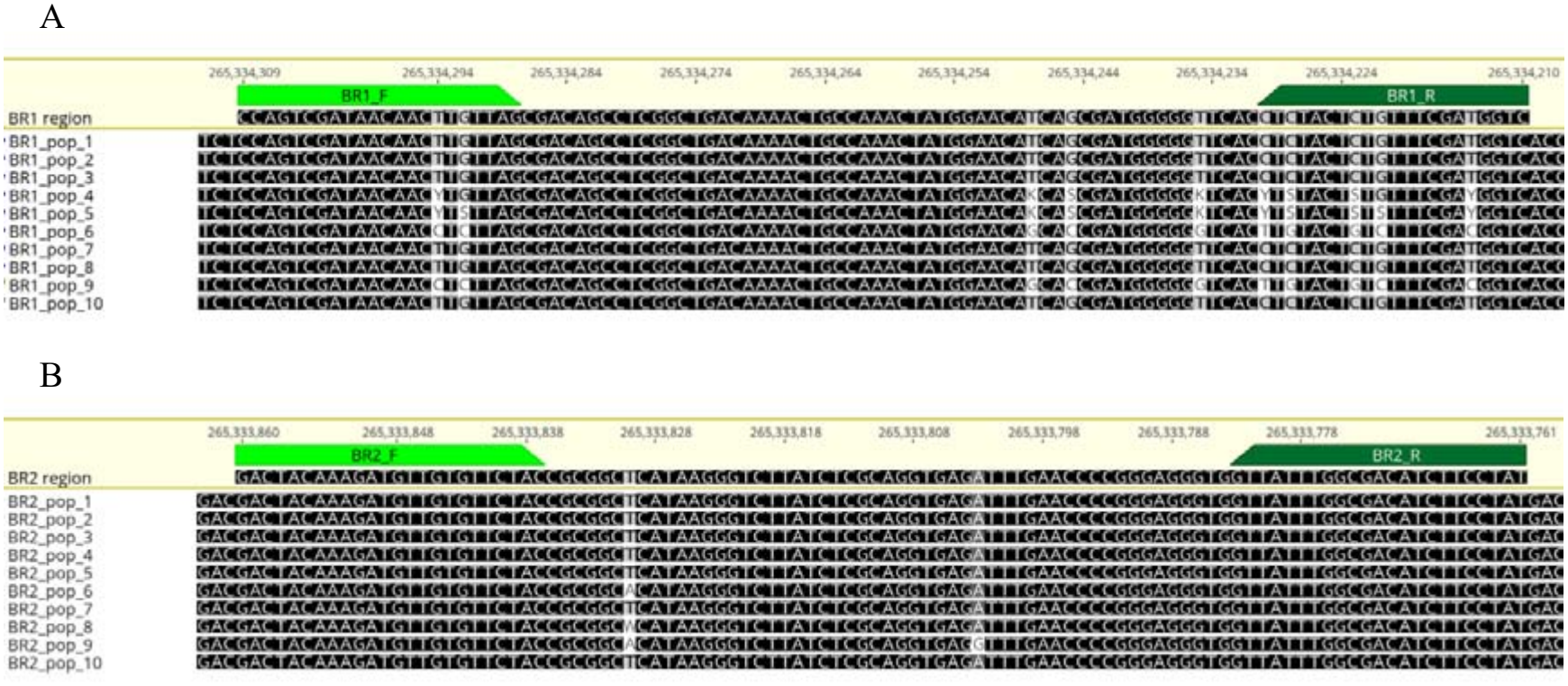
Sequence alignment of the target region across 10 representative *Apera spica-venti* populations for candidate primer sets compared to the *A. spica-venti* genome reference sequence of locus 5326. (A) Sequence alignment of the BR1 target region shows multiple single nucleotide polymorphisms (SNPs) within both forward and reverse primer-binding sites across populations 4, 5, 6, and 9. (B) Sequence alignment of the BR2 target region demonstrates 100% nucleotide identity across all 10 populations within the forward and reverse primer-binding sites, with sequence variation restricted exclusively to the internal amplicon region. Bases not highlighted with a black background are mismatched bases.

In contrast, candidate primer pair BR2 exhibited 100% sequence conservation across all 10 population samples within both its forward and reverse binding sites (Figure 5B). Polymorphisms in the BR2 amplicon were restricted exclusively to the internal 53 bp region flanked by the primers. Because primer-binding site polymorphisms can reduce PCR efficiency, introduce amplification bias, and undermine the reliability of species-wide assays, candidate set BR1 was excluded from further testing. We selected the BR2 primer pair as the optimal candidate for downstream deep NGS amplicon sequencing across the full population cohort.

### 3.5. Targeted NGS Profiling and Variant Calling

Targeted amplicon sequencing of BR2 amplicons yielded an average of 83,250 raw paired-end reads per sample (range: 56,710–111,790 reads), corresponding to a mean yield of 20.88 megabases (Mb) per sample (range: 14.22–28.03 Mb). Following initial quality filtering using fastp, an average of 76,580 reads (91.99%) per sample passed quality thresholds (range: 53,270–101,930 reads). Across filtered reads, 93.85% of bases exceeded a Phred quality score of Q > 20 and 90.03% exceeded Q > 30. The post-filtering mean read length was 183.8 bp (range: 128–207 bp) with a consistent mean GC content of 49.74% (range: 49.47–49.90%). Cleaned reads were subsequently mapped to the 400 bp reference sequence of locus 5326 spanning BR2 primer binding sites using ReferenceBased.sh and CreateBAMs.sh to construct coordinate-sorted BAM files. Sequencing resulted in complete coverage of the BR2 amplicon. The percentage of read pools mapping ranged from 91.30-99.25%. Mutect2 inferred 12 high-confidence variant positions and no indels within the sequence intervening BR2 primer binding sites (Figure 6), for which FAD ranged from 18,285.20 to 25,308.20 (mean FAD = 22,026.82). A total of 260 high-confidence variants were called across the populations (Figure 6), all of which were SNPs. Ten variants were bi-allelic and two were tri-allelic (POS 94 and 270), each of the latter with two alternative alleles. All 12 variant sites were inferred in all populations. Because the variant sites are identical across all evaluated cohorts, the variants annotated in Figure 6 are those of Population 1 as a representative profile. Most importantly, no variants were identified within either the forward or reverse BR2 primer-binding sites across any of the population pools, corroborating the complete target-site conservation observed during initial Sanger sequencing.

**Figure 6.**
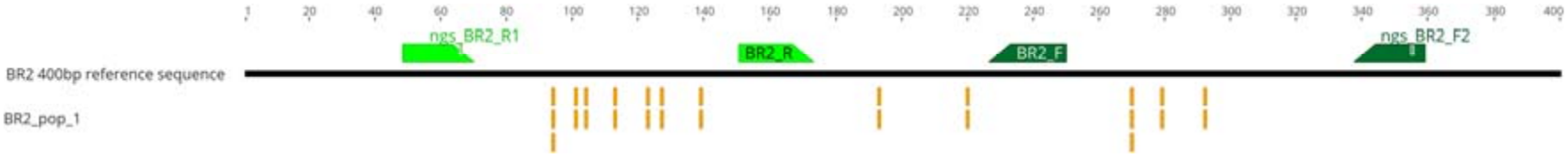
Representative genomic variant positioning within the target amplicon of locus 5326 BR2 region for *A. spica-venti* Population 1 using GATK Mutect2. Rescued single nucleotide polymorphisms (SNPs), indicated by yellow bars, highlight the 12 polymorphic positions shared across all 10 studied *A. spica-venti* population pools.

### 3.6. Population-level Allele and Haplotype Profiling

Fragment-based allele frequencies varied among the population pools, spanning trace background levels (0.00003) to major population alleles (0.6781; Figure S3; pooled_population_allele_frequencies.tsv; see Data Availability Statement). All 10 populations shared high-frequency polymorphisms, most notably POS 220 (A→T; mean=0.4902, range: 0.2481-0.6781), POS 292 (C→G; mean=0.4636, range: 0.2338-0.6556), POS 94 (G→T; mean=0.4189, range: 0.2066-0.6156), and POS 279 (T→A; mean=0.3359, range: 0.1682-0.4479). In contrast, minor alleles at triallelic sites POS 94 (G → A; mean= 0.0070) and POS 270 (G → T, mean= 0.0113) were identified only at low frequencies in their respective populations. As expected for physically near substitutions, evidence of linkage was provided by some alleles exhibiting identical frequencies substitutions – such as POS 101 (C→G) and 104 (C→T) (mean=0.2194, range: 0.0704-0.3817).

Haplotype phasing recovered 38 haplotypes passing sub-singleton filtering, of which 14 (Hap 1-14) met the single individual frequency threshold (Figure S4). Our phasing confirmed the linkage of POS 101 and 104. Nine of the 14 haplotypes were present in all populations, with the top eight comprising 50.05-94.74% of haplotypes in each population. Haplotype 1, matching the reference sequence, was the most common (mean=0.3429, range: 0.1136-0.6289), particularly in pools 1 and 2 (0.6074 and 0.6289, respectively), followed by haplotype 2 (mean=0.0912, range: 0.0293-0.1949). Structuring amongst populations was low (Figure S5), with locus-level F_ST_ (0.0348) driven mostly by haplotype 1 (F_ST_=0.0918) and haplotype 2 (F_ST_=0.0101), and was highest between pools 1 and 6 (pairwise F_ST_= 0.158) followed by pools 2 and 6 (pairwise F_ST_ =0.145).

## 4. DISCUSSION

Our findings demonstrate that publicly available Angiosperms353 datasets can serve as a practical and cost-effective foundation upon which to develop species-specific nuclear markers for *Apera spica-venti* and other non-model biomonitoring targets. Over time, researchers have used various approaches to create diagnostic markers for identifying target species or discriminating closely related taxa in bulk seed samples or soil seed banks. For instance, early diagnostic workflows utilized RAPD markers to identify tiny seeds of parasitic *Orobanche* species (Joel et al., 1996). Later studies utilized SNP polymorphisms in traditional DNA barcoding regions, including ITS and chloroplast genes, for species identification (Román et al. 2007; Patterson et al. 2017). Recent workflows have increasingly integrated omics data; Mitiku et al. (2022) designed primers specific for *Striga* species using transcriptome data to be able to detect seed contamination in soil, whereas Brusa et al. (2021) used genomic assembly data of several *Amaranthus* species to identify SNPs unique to *A. palmeri* for detecting contamination in crop seeds. Standardized nuclear probe sets, such as Angiosperms353 (Johnson et al., 2019), and repositories providing open access to the resulting loci, promise a paradigm shift for developing molecular toolkits in non-model organisms, with the Kew Tree of Life Explorer (release 4; Baker et al., 2022) currently offering data from 20,375 species.

Recent divergence, hybridization and shared ancestral variation can leave traditional barcodes with insufficient diagnostic resolution in closely related *Poaceae* species (Hollingsworth et al., 2011; Braukmann et al., 2017; Krawczyk et al., 2018). As opposed to chloroplast genome sequences, Angiosperms353 targets biparentally inherited, single-copy nuclear loci (Johnson et al., 2019). While there are many highly conserved gene regions that can be captured across many flowering plants using the Angiosperms353 probe set, flanking intronic and intervening gene sequences are increasingly recognized to vary enough to be useful amongst close relatives (Johnson et al., 2019; Slimp et al., 2021). Rather than relying on whole-genome sequencing, our work demonstrates that researchers can mine rapidly expanding community resources for the development of species-specific primers that are also informative at the population level. Although the approach we present here depends on the inclusion of the target species in the available resource, large-scale initiatives such as the Plant and Fungal Trees of Life project at the Royal Botanic Gardens, Kew are rapidly expanding taxonomic coverage and aim to eventually sequence Angiosperms353 loci for at least one species from every angiosperm genus (Baker et al., 2022).

In this study, Sanger sequencing revealed SNPs in the binding regions of one of the primer pairs (BR1), demonstrating how reliance on single-sample sequencing can result in false negatives in wild, outcrossing populations. Therefore, it is important to test whether the primers targeting a particular species are universal across different populations within one or, preferably, several geographical areas. It is advisable to test a large number of individuals from various populations. For example, Brusa et al. (2021) used DNA from 20 different populations of *Amaranthus palmeri* when designing species-specific primers. While Sanger sequencing can be used for that purpose, high-depth Illumina amplicon sequencing is a cost- and time-effective alternative for testing large numbers of individuals that may be heterozygous or contain indel sites. Low-frequency variants can be detected using that approach, which otherwise could be missed when analysing a limited number of individuals. Here we further improved the cost and time required by pooling samples, which we recommend if testing the frequency of genetic variation within the primer binding sites is the main objective of the sequencing. Although individually barcoded samples allow for the highest-resolution population genetic inferences, common population genetic descriptors are being adapted for use with pooled sequencing (Hivert et al., 2018). In this study, the modified ISSRseq pipeline in combination with Mutect2, haplotype reconstruction, and pool-seq optimized and sample size-corrected filtering of variants and recovered high-confidence high and low-frequency haplotypes across pooled samples, while simultaneously verifying that BR2 binding sites are universally conserved across sampled Latvian *A. spica-venti* genotypes.

All 10 pooled *A. spica-venti* populations exhibited a relatively consistent polymorphism profile, sharing all 12 variant sites, key high-frequency alleles (positions 94, 220, 279, 292), and nine of 14 haplotypes. The low degree of genetic structuring across populations likely reflects extensive gene flow facilitated by wind-mediated pollen dispersal, as well as human-assisted seed transport through agricultural machinery and commercial seed trade (Warwick et al. 1985). Importantly, these results suggest at least regional reliability of our BR2 marker-based toolkit. This work was confined to *A. spica-venti* populations in Latvia, which represent a small portion of the distribution area of this species in Europe and on the American continent. While species introduced outside their native range may have lower genetic variation compared to the populations in the native range due to bottlenecks and the “founder effect”, there is also a possibility of increased diversity in the non-native ranges. Such is the case for the out-crossing invasive species *Centaurea solstitialis*, where high genetic diversity outside the native range could be explained by adaptation to new conditions leading to further evolution (Eriksen et al. 2014). Individuals from a wider geographic range should be compared to determine whether the sequence of the designed species-specific markers is conserved enough to be used for detection of a cosmopolitan species anywhere or local variations are required. Future work should test broader European and North American populations.

Our initial off-target panel prioritized common co-occurring species rather than phylogenetic proximity, with *Alopecurus myosuroides* subsequently added as a closely related and potentially co-occurring grass weed. Future specificity validation could expand screening across additional close relatives and intraspecific genotypes of non-target taxa to additionally assess sequence polymorphism at primer-binding sites. The assay’s robustness should also be evaluated across a range of PCR conditions, including annealing temperatures, cycle numbers, and master mix chemistries, to refine specificity thresholds before routine diagnostic use. However, the taxonomic breadth of off-target panels is of course subjective and should be restricted to potentially co-occurring species, since it is reasonable to expect that species-specific priming is difficult to achieve for many loci.

The primer design workflow presented in this study was used to design species-specific primer pairs one of which (BR2) proved to be conserved across all tested *A. spica-venti* genotypes in Latvia. The lower template DNA yield and purity observed in a subset of our field-collected *A. spica-venti* was due to late-season field collection of senescent stem tissue with degraded DNA. As it is difficult to reliably predict plant developmental stage and degree of tissue senescence in variable conditions, either fresh vegetative tissues or mature seeds from enough individuals must be collected to represent genetic diversity. In our study, mature seeds were successfully harvested from seven of the 10 sampled populations, providing a reliable back-up strategy when field-collected vegetative tissue yielded low-quality DNA. We found both materials to be useful for studying the genetic diversity of populations, however, future field surveys of arable grass weeds, adopting a two-step seed collection-germination approach would be preferable, as it provides material for further tests if necessary. The intentionally short, 100-bp BR2 amplicon makes the assay a promising candidate for adaptation to qPCR. Adaptation to isothermal platforms such as LAMP could also be explored for applications where field-portable detection is desirable.

## 5. CONCLUSIONS

Publicly available repositories represent untapped resources for designing species-specific, intraspecifically conserved nuclear markers for non-model plants without a reference genome. By combining Angiosperms353 target-capture data with stringent mispriming filters, Sanger sequencing, and pooled deep sequencing, we demonstrate a rapid and cost-efficient strategy for diagnostic marker development, especially when standard barcoding loci either lack sufficient resolution or have not yet been developed. Because Angiosperms353 datasets are already widely available across more than 20,000 flowering plant species, we believe this hybrid computational and experimental framework can be readily applied to develop biomonitoring toolkits across diverse non-model plant taxa. The resulting primer pair (BR2), designed for Angiosperms353 locus 5326, provides a rapid and specific tool for identifying *A. spica-venti*. Pooled, deep sequencing across Latvia confirmed complete priming site conservation and the presence of 14 haplotypes within Latvian populations, further evidencing the use of Angiosperms353 loci for population genetic insights. Further testing across geographically diverse weed populations and environmental DNA samples will help establish the assay’s diagnostic performance for agricultural biomonitoring.

## DATA AVAILABILITY STATEMENT

Raw sequence reads for the *A. spica-venti* pooled population samples of 5326 loci spanning BR2 binding region have been submitted to the GenBank under BioProject No. PRJNA1579798 [raw Illumina reads for our study will be publicly available upon acceptance]. All custom scripts and associated BAM and VCF files generated in this study are publicly available in a GitHub repository (https://github.com/ekaktina/Apera) and archived on Zenodo (https://zenodo.org/records/25326107).

## ACKNOWLEDGMENTS

We gratefully acknowledge the National Institute of Research and Innovation (NIRI) (Riga, Latvia) for performing amplicon library preparation, quality control, and Illumina sequencing. We thank Otterbein University Information Technology service for supporting secure remote server access to carry out the bioinformatic analyses. We also thank the private landowners for allowing us to use their crop fields for sample collection. This work was financially supported by the Latvian Council of Science, project lzp-2023/1-026 “Development of DNA markers for detection of loose silky bent (*Apera spica-venti*) seeds in soil seed banks” and by a grant awarded by the Otterbein University Faculty Scholarship and Development Committee.

Artificial intelligence generated content: the authors used Gemini 3.5 Flash-Lite (Google; accessed December 2026) and Gemini 4 Argon (Google; accessed November 2026) to assist with generating custom Python scripts and refining the English language and manuscript text structure for clarity. These tools were not used to generate scientific content, interpret data, or draw conclusions. The authors manually verified all code and reviewed and approved the final text.

## AUTHOR CONTRIBUTIONS

BTS, JN, AB and EK conceived and designed the study. BTS acquired existing sequence datasets, and EK, JN and AB collected the plant and seed samples. EK, BTS, NIR, and NK generated the experimental data, and EK and BTS performed bioinformatic processing, data analysis, and interpretation. EK, BTS, and JN wrote the manuscript, and all authors (EK, BTS, NIR, AB, JN, and NK) critically revised, edited, and approved the final version for publication.

## CONFLICTS OF INTEREST

The authors declare no conflicts of interest.

## FUNDING

This research was funded by the Latvian Council of Science, project “Development of DNA markers for detection of loose silky bent (*Apera spica-venti*) seeds in soil seed banks”, lzp-2023/1-026, and a grant awarded by the Otterbein University Faculty Scholarship and Development Committee.

## Notes

https://github.com/ekaktina/Apera

### Competing Interest Statement

The authors have declared no competing interest.

