## supplementary tables and figures for "Leveraging the Angiosperms353 Probe Set for Biomonitoring: a Case Study in *Apera spica-venti*"

**Supplementary Table S1**. Established weed and crop panel and summary of genomic DNA extraction yield and spectrophotometric purity (A_260_/A_280_, A_260_/A_230_).

| No. | Weed species | Family | DNA conc., ng/μL | A_260_/A_280_ | A_260_/A_230_ |
| --- | --- | --- | --- | --- | --- |
| 1. | *Atriplex patula* | *Chenopodiaceae* | 34.4 | 1.80 | 1.05 |
| 2. | *Avena fatua* | *Poaceae* | 189.6 | 1.86 | 0.47 |
| 3. | *Bromus mollis* | *Poaceae* | 178.9 | 1.86 | 1.23 |
| 4. | *Capsella bursa-pastoris* | *Brassicaceae* | 20.9 | 1.78 | 0.88 |
| 5. | *Chenopodium album* | *Chenopodiaceae* | 13.0 | 1.77 | 0.13 |
| 6. | *Cirsium arvense* | *Asteraceae* | 19.7 | 1.68 | 0.13 |
| 7. | *Echinochloa crus-galli* | *Poaceae* | 43.5 | 1.82 | 0.10 |
| 8. | *Elymus repens* | *Poaceae* | 184.9 | 1.86 | 1.04 |
| 9. | *Fumaria officinalis* | *Papaveraceae* | 21.9 | 1.79 | 0.09 |
| 10. | *Galeopsis tetrahit* | *Lamiaceae* | 17.7 | 1.76 | 0.35 |
| 11. | *Galium aparine* | *Rubiaceae* | 16.6 | 1.85 | 0.07 |
| 12. | *Lamium purpureum* | *Lamiaceae* | 62.4 | 1.80 | 0.42 |
| 13. | *Matricaria inodora* | *Asteraceae* | 49.3 | 1.81 | 0.22 |
| 14. | *Papaver rhoeas* | *Papaveraceae* | 45.3 | 1.82 | 0.51 |
| 15. | *Polygonum aviculare* | *Polygonaceae* | 12.7 | 1.71 | 0.08 |
| 16. | *Polygonum lapathifolium* | *Polygonaceae* | 29.8 | 1.85 | 0.77 |
| 17. | *Sinapis arvensis* | *Brassicaceae* | 17.5 | 1.83 | 0.14 |
| 18. | *Sonchus arvensis* | *Asteraceae* | 46.7 | 1.81 | 0.20 |
| 19. | *Stellaria media* | *Caryophyllaceae* | 7.2 | 2.59 | 0.01 |
| 20. | *Viola arvensis* | *Violaceae* | 27.5 | 1.81 | 0.46 |
| 21. | *Hordeum vulgare L.* | *Poaceae* | 85.7 | 1.80 | 1.35 |
| 22. | *Triticum sp.* | *Poaceae* | 263.6 | 1.87 | 1.91 |
| 23. | *Alopecurus myosuroides* | *Poaceae* | 18.1 | 1.84 | 0.57 |

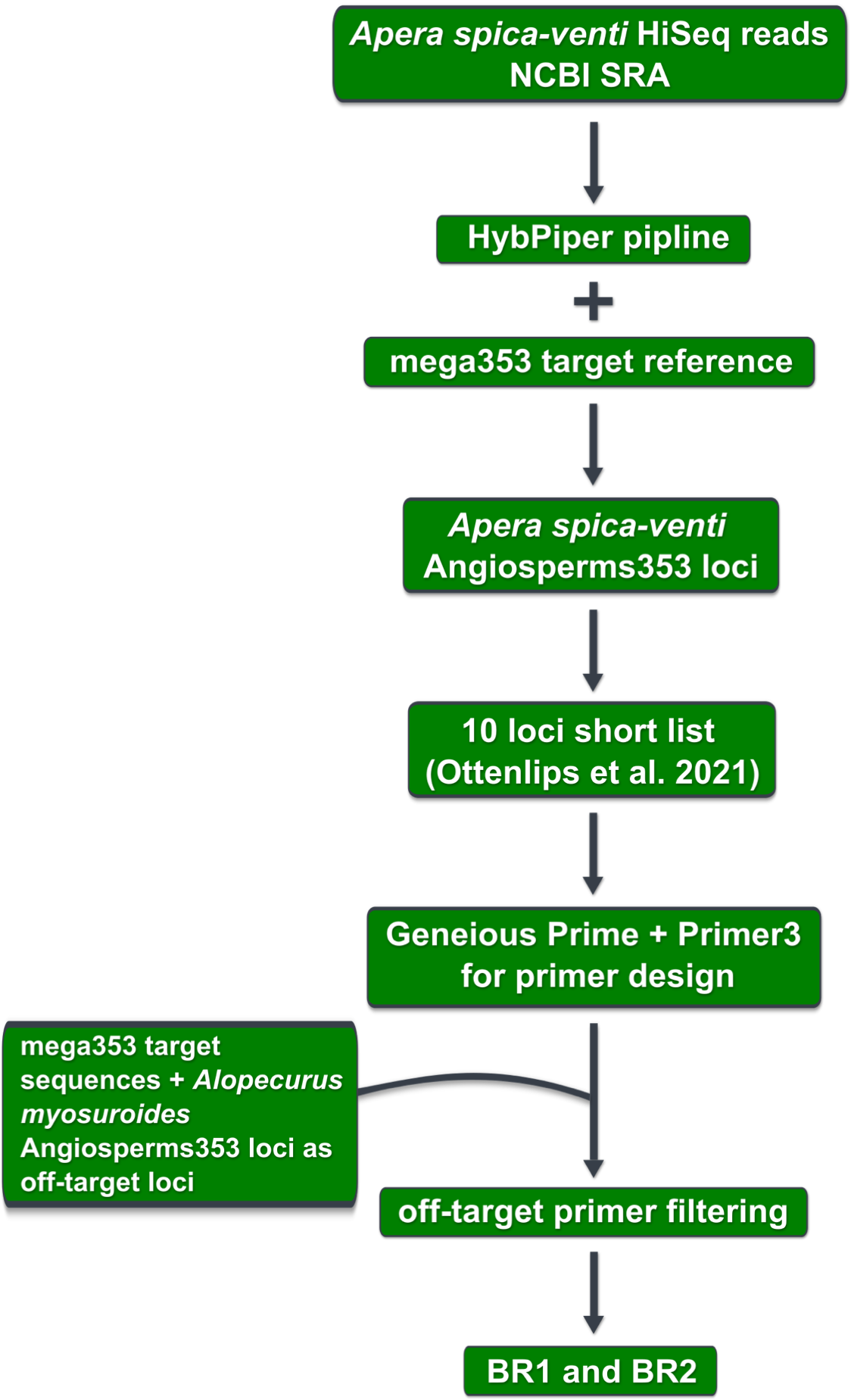

**Supplementary Figure S1.** The bioinformatics workflow for species-specific *in silico* primer design. Publicly available *A. spica-venti* Illumina HiSeq reads (NCBI SRA) were assembled against the mega353 target reference using the HybPiper pipeline, then filtered to a 10 loci shortlist following Ottenlips et al. (2021) and used for primer design in Geneious Prime via Primer3. Candidate primers were screened against mega353 target sequences and *Alopecurus myosuroides* Angiosperms353 loci to eliminate cross-amplification risk, yielding primer pairs BR1 and BR2. Figure was created using Inkscape (v1.4.2; https://inkscape.org).

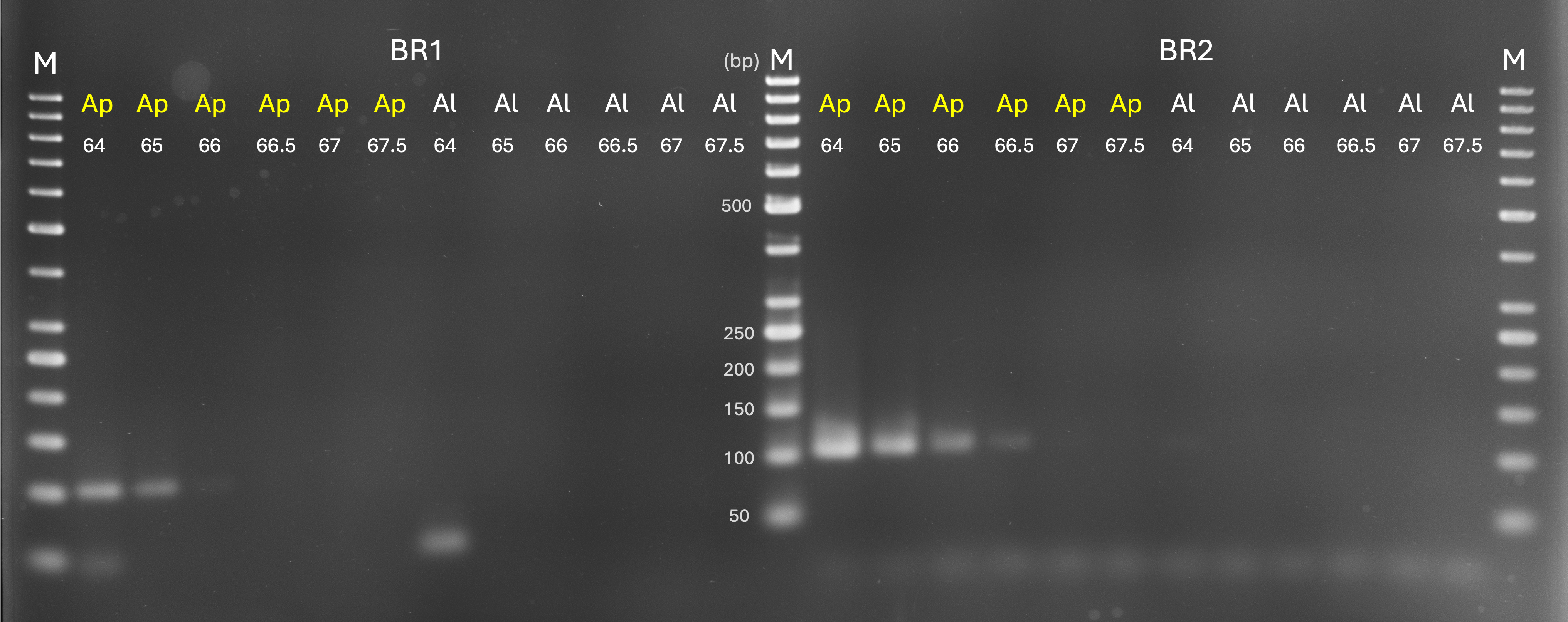

**Supplementary Figure S2**. Representative agarose gel (2.7%) electrophoresis across an annealing temperature gradient (64.0–67.5 °C) demonstrates that temperatures ≥ 65.0 °C eliminate off-target amplification in *Alopecurus myosuroides* (Al) while preserving specific *Apera spica-venti* (Ap) detection for candidate primer sets BR1 and BR2. Expected target amplicons measure 100 bp in length. Lane M - 50 bp DNA Ladder (Thermo Scientific).

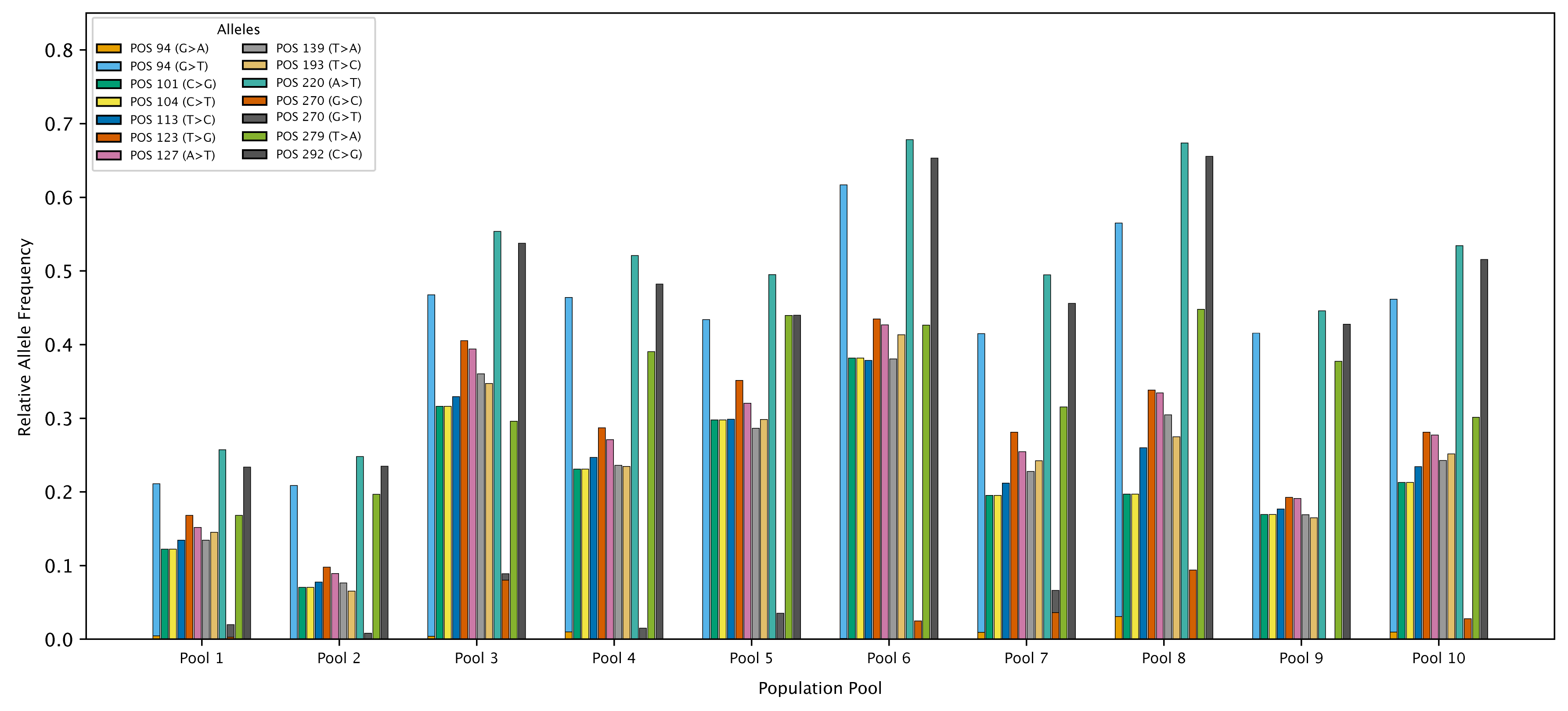
 **Supplementary Figure S3**. *Apera spica-venti* populations share major nuclear polymorphisms alongside population-specific low-frequency alleles across 12 target sites. Hybrid bar chart depicts fragment-based allele frequencies across 10 pooled *A. spica-venti* populations.

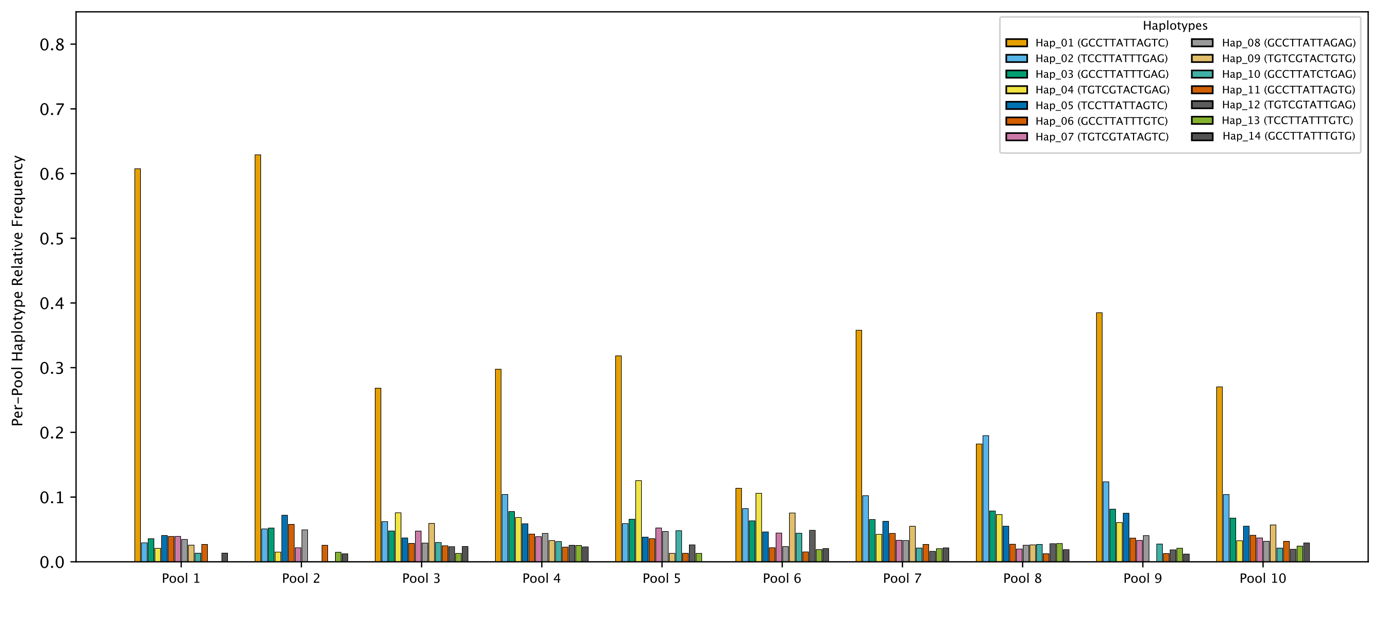

**Supplementary Figure S4.** The reference haplotype (Hap_01) was predominant in all but pool 8, where the relative frequencies between it and haplotype 2 were approximately equal. Bars depict relative frequences of the 14 phased haplotypes that met the single-individual detection threshold.

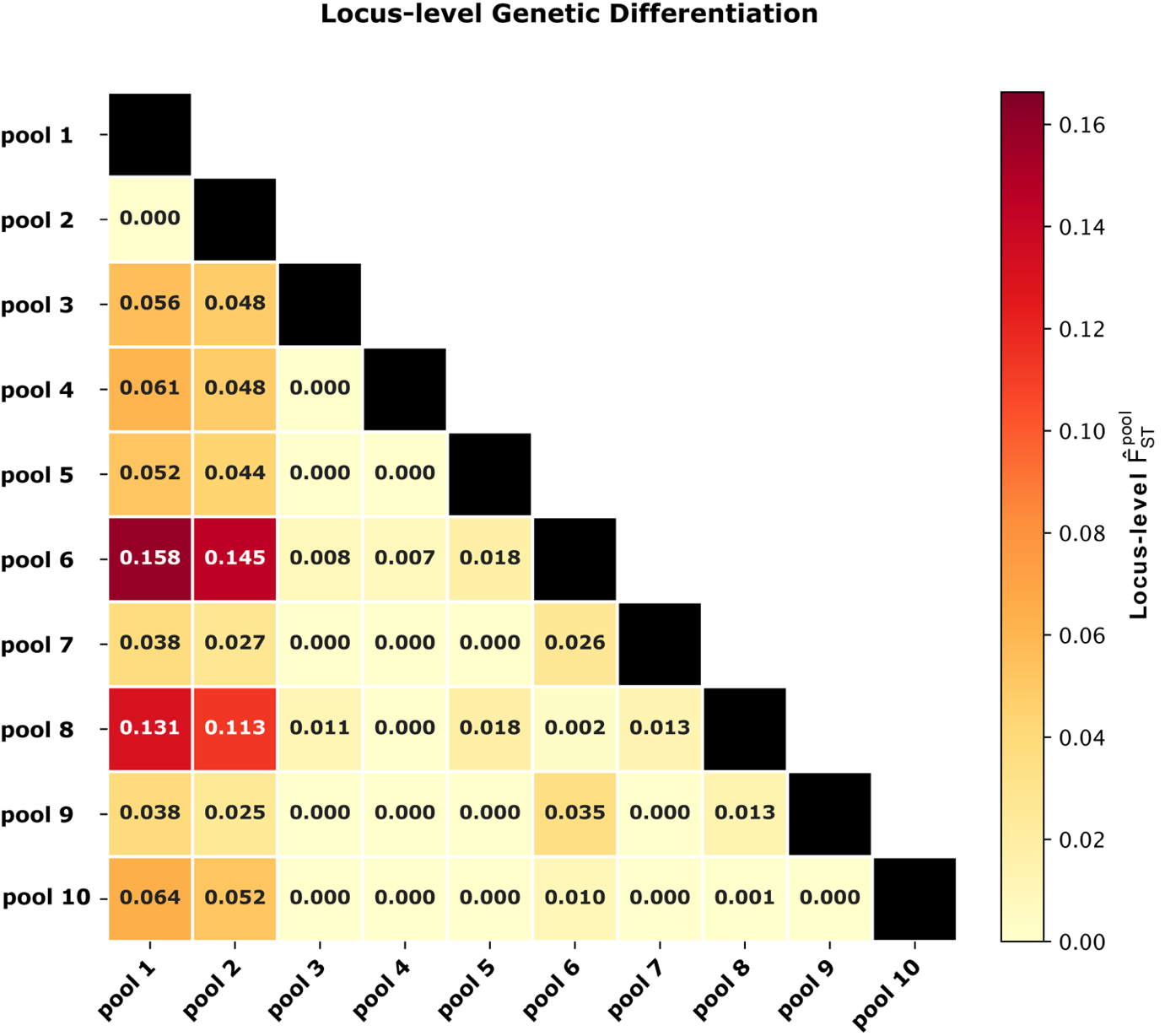
**Supplementary Figure S5.** Locus-level genetic structure (poolseq-adjusted Fst; Hivert et al., 2018) amongst *Apera spica-venti* populations across Latvia is low, ranging from 0 to 0.158. The lower-triangular heatmap displays pool-seq adjusted pairwise Fst values for our locus 5326 amplicon, with negative estimates adjusted to 0.000. Cell shading scales from no differentiation (pale yellow, 0.000) to higher differentiation (dark red, maximum F_ST_pool = 0.158), with black squares denoting diagonal self-comparisons.
